# Tracking spatial dynamics in tumor-fibroblast spheroids: live confocal and fixed light-sheet 3D imaging

**DOI:** 10.64898/2026.12.15.774182

**Authors:** Nora Hapek, Luca Sara Gerhat, Viktor Pal, Filippo Piccinini, Istvan Grexa, Maria Harmati, Akos Diosdi, Peter Horvath

**Affiliations:** Synthetic and System Biology Unit, HUN-REN Biological Research Centre, Temesvári krt. 62, 6726 Szeged, Hungary; Doctoral School of Biology, University of Szeged, Közép fasor 52, 6726 Szeged, Hungary; Single-Cell Technologies Ltd, Szeged, Jobb Fasor 6-10, 6726 Szeged, Hungary; HUN-REN Office for Supported Research Groups, HUN-REN BIOMAG Research Group, Alkotmány utca 29, 1054 Budapest, Hungary; Department of Medical and Surgical Sciences (DIMEC), University of Bologna, Via G. Massarenti 9, 40138 Bologna, Italy; IRCCS Istituto Romagnolo per lo Studio dei Tumori (IRST) “Dino Amadori”, Via Piero Maroncelli 40, 47014 Meldola (FC), Italy; Institute of AI for Health, Helmholtz Zentrum München, Ingolstädter Landstraße 1, 85764 Neuherberg, Germany

**Keywords:** 3D co-culture spheroids, Single-cell level resolution, Spatial organisation, Multimodal imaging, Time-resolved imaging

## Abstract

Three-dimensional (3D) co-culture spheroids provide a model for investigating cellular interactions and organisation in a complex microenvironment. Here, we present a microscopy dataset of 135 spheroids composed of HeLa Kyoto tumor cells and MRC-5 fibroblasts, combining high-throughput live-cell fluorescence imaging with light-sheet fluorescence microscopy. Live-cell imaging captures changes during spheroid development over time, while light-sheet fluorescence microscopy provides complementary 3D information on cellular morphology, position and spatial organisation at defined time points. The combination of the imaging modalities supports the investigation of cellular heterogeneity, spheroid morphology and the spatial relationships between different cell populations. The dataset also includes nuclear segmentation results, which may serve as a reference for benchmarking newly developed image analysis methods. It further provides a resource for quantitative analysis at spheroid and single-cell level, as well as for the development of image analysis methods (*e*.*g*., cell tracking) for 3D microscopy. Finally, the combined imaging approach may serve as a methodological reference for integrating high-throughput live-cell imaging with single-cell level 3D analysis in co-culture spheroid models.

## Background & Summary

While two-dimensional (2D) cell cultures are the conventional and more practical means of comprehending biological processes, 3D-oids offer an alternative approach to investigate not only cellular morphology but also cellular organisation and interactions within a representative three-dimensional (3D) environment^1,2^. These models allow the examination of how the surrounding microenvironment and spatial relationships between cells influence cellular morphology and behaviour^1^.

Among 3D-oids, spheroid models represent a clearly defined multicellular 3D system that serves as the foundation for more intricate models^3^. Due to their standardised architecture and controlled experimental conditions, spheroids offer a reproducible platform for studying cell-cell interactions^3,4,5^. In particular, co-culture spheroid models facilitate the investigation of crosstalk between tumor cells and stromal components, such as fibroblasts, within a physiologically relevant 3D microenvironment^6,7,8^.

Although whole-spheroid analysis provides information about overall morphology and structure, it offers limited insight into the characteristics and spatial distribution of individual cells. Single-cell-level analysis allows cellular heterogeneity to be examined in detail, including differences in cell morphology, spatial distribution, and interactions with neighbouring cells^9^. This level of detail is particularly relevant in co-culture models, where the behaviour of different cell populations may differ^6,10^.

High-throughput widefield and confocal live-cell imaging approaches are widely used for monitoring cell behaviour over time. Although these methods generate large amounts of image data, their resolution is often insufficient for single-cell-level analysis in 3D^11^. To overcome this limitation, light-sheet fluorescence microscopy (LSFM) enables volumetric, high-resolution imaging of 3D samples, although it requires time consuming sample preparation^12^. The combined use of these approaches provides complementary information, allowing cellular behaviour to be monitored over time while offering detailed information on cellular morphology and spatial organisation within the 3D structure^10^.

At the same time, the large data generated by 3D imaging makes image analysis challenging as the acquired volumes contain complex spatial information and multiple timepoints. Therefore, suitable computational approaches are needed to process this amount of data and extract meaningful information about cellular morphology and the spatial distribution of individual cells^6,11,13,14^.

Thus, there is a need for combining high-resolution, true 3D imaging information, which typically exhibit lower throughput, and high-throughput live-cell imaging data with lower quality^7,15,16^. Achieving this would allow the simultaneous monitoring of large cell populations in 3D environments, facilitating a deeper understanding of cellular morphology, responses, interactions, communication networks, and spatial positioning, while supporting further development of computational image analysis methods.

The dataset (publicly available on *Figshare*) consists of 3D co-culture spheroids generated from HeLa Kyoto tumor cells and MRC-5 fibroblasts for a total of 300 cells per spheroid, precisely 60 HeLa Kyoto cells and 240 MRC-5 fibroblasts. Fibroblasts were added 24 hours after tumor cell seeding, and samples were either fixed at defined time points or tracked over another 24-hour period to capture changes during spheroid development. Following fibroblast addition, the samples were divided into two separate imaging pipelines: high-throughput live-cell imaging and LSFM of fixed spheroids at selected time points (Fig.1).

**Figure 1.**
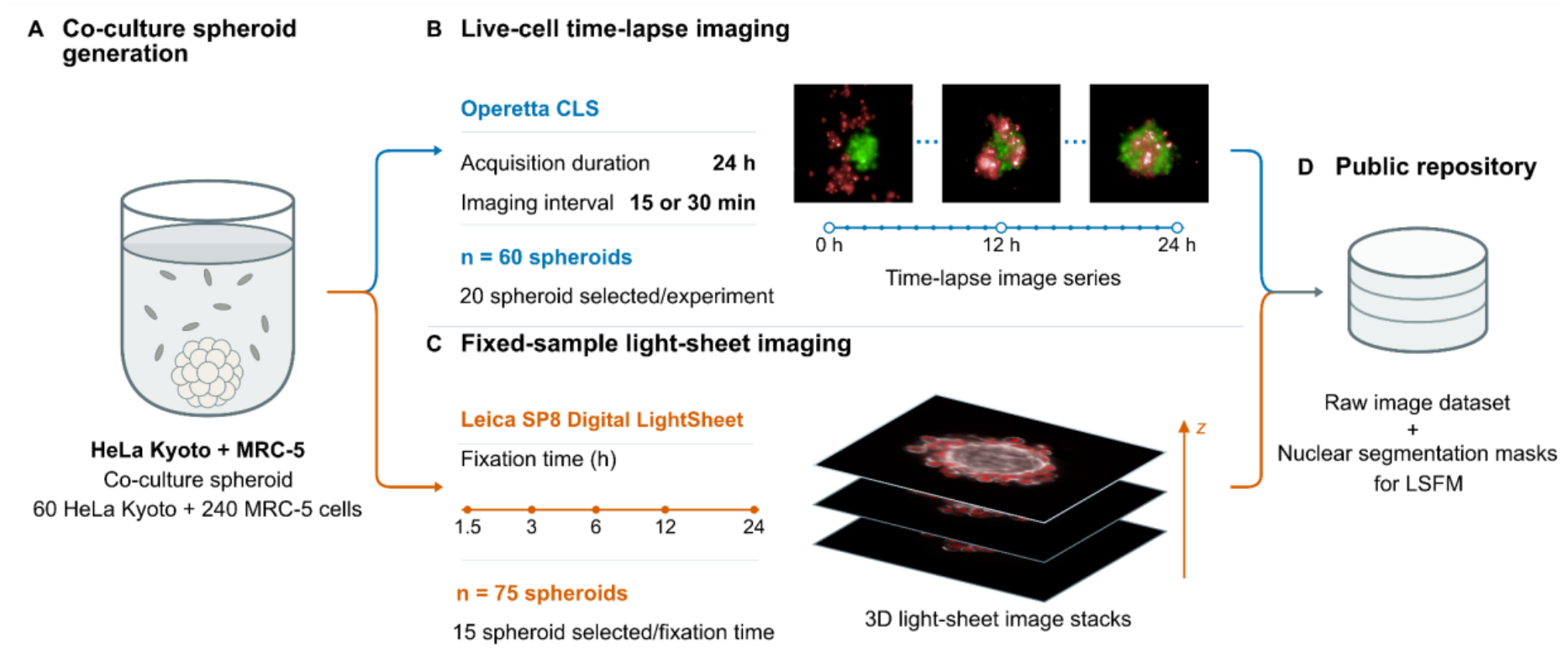
Experimental workflow for the generation and multimodal imaging of HeLa Kyoto–MRC-5 co-culture spheroids. (**A**) Generation of co-culture spheroids from HeLa Kyoto tumor cells and MRC-5 fibroblasts. Following spheroid formation, samples were assigned to two imaging workflows. (**B**) Live-cell time-lapse imaging performed using the Operetta CLS high-content analysis system. Images were acquired over 24-hour at intervals of 15 or 30 min, resulting in a time-lapse image series. A total of 60 spheroids were imaged across three parallel experiments. Representative images acquired at 0, 12 and 24 hours are shown. (**C**) Fixed-sample light-sheet fluorescence microscopy performed using a Leica SP8 Digital LightSheet microscope. Separate spheroid samples were fixed at 1.5, 3, 6, 12 and 24 hours after MRC-5 fibroblast addition and imaged to generate 3D image stacks. A total of 75 samples were included in this workflow. The number of z-slices varied between 45 and 118 per image stack. (**D**) The raw microscopy image datasets from both imaging approaches are available in a public repository, together with the corresponding processed data, including nuclear segmentation masks for a total of 29,259 nuclei from the LSFM image dataset.

Live-cell imaging was performed using a high-throughput confocal imaging system, enabling the monitoring of cellular behaviour over time. The live-cell imaging dataset comprises 60 spheroids (n = 60), including brightfield images and three fluorescence channels, acquired over 24 hours at 64 sequential time points (Fig.2). In addition, 15 spheroids were fixed at five time points (1.5, 3, 6, 12 and 24 hours after fibroblast addition), giving a total of 75 spheroids for LSFM (n = 75) (Fig.3). The high-quality LSFM images enabled single-cell resolution, allowing CellTouch 3D segmentation to be used for cell counting in each group^17^ (Fig. 4).

**Figure 2.**
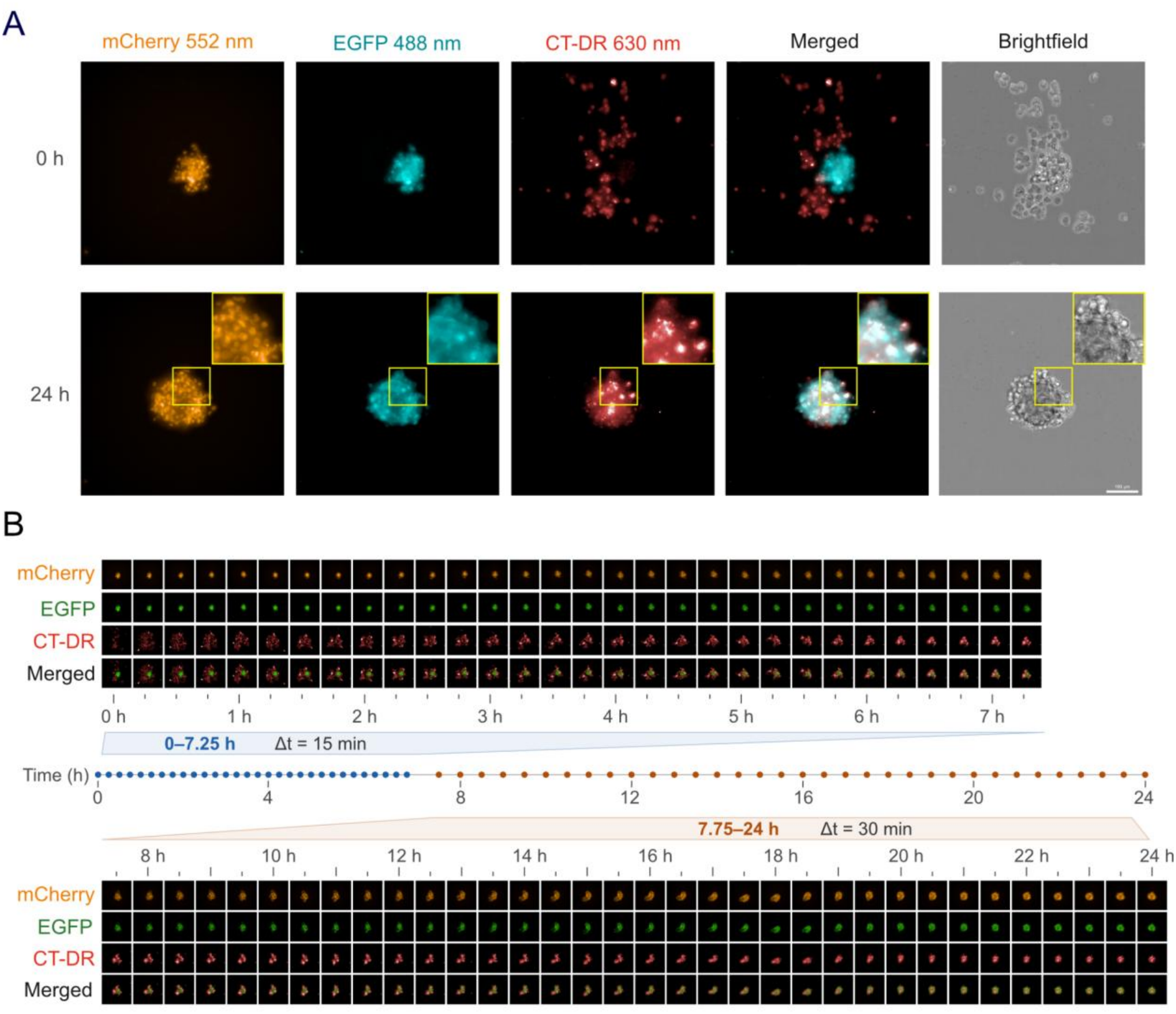
Time-resolved imaging of HeLa Kyoto–MRC-5 co-culture spheroids using high-throughput live-cell imaging. (**A**) Representative fluorescence and brightfield images of co-culture spheroids immediately after the addition of MRC-5 fibroblasts (0 h) and after 24 hours of co-culturing. HeLa Kyoto cells express H2B-mCherry (orange) and EGFP-α-tubulin (cyan), while MRC-5 fibroblasts are labelled with CellTracker Deep Red (CT-DR; red). Scale bar: 100 µm. Enlarged regions (60% magnification) are indicated by yellow frames. (**B**) Representative time-lapse image sequences of a spheroid showing changes in the distribution of the two cell populations during 24 hours. Images were acquired at 15-min intervals during the first 7.25 hours and at 30-min intervals from 7.75 to 24 hours. Individual fluorescence channels are shown alongside merged images combining the EGFP and CT-DR channels. Image dimensions: 641 × 641 µm.

**Figure 3.**
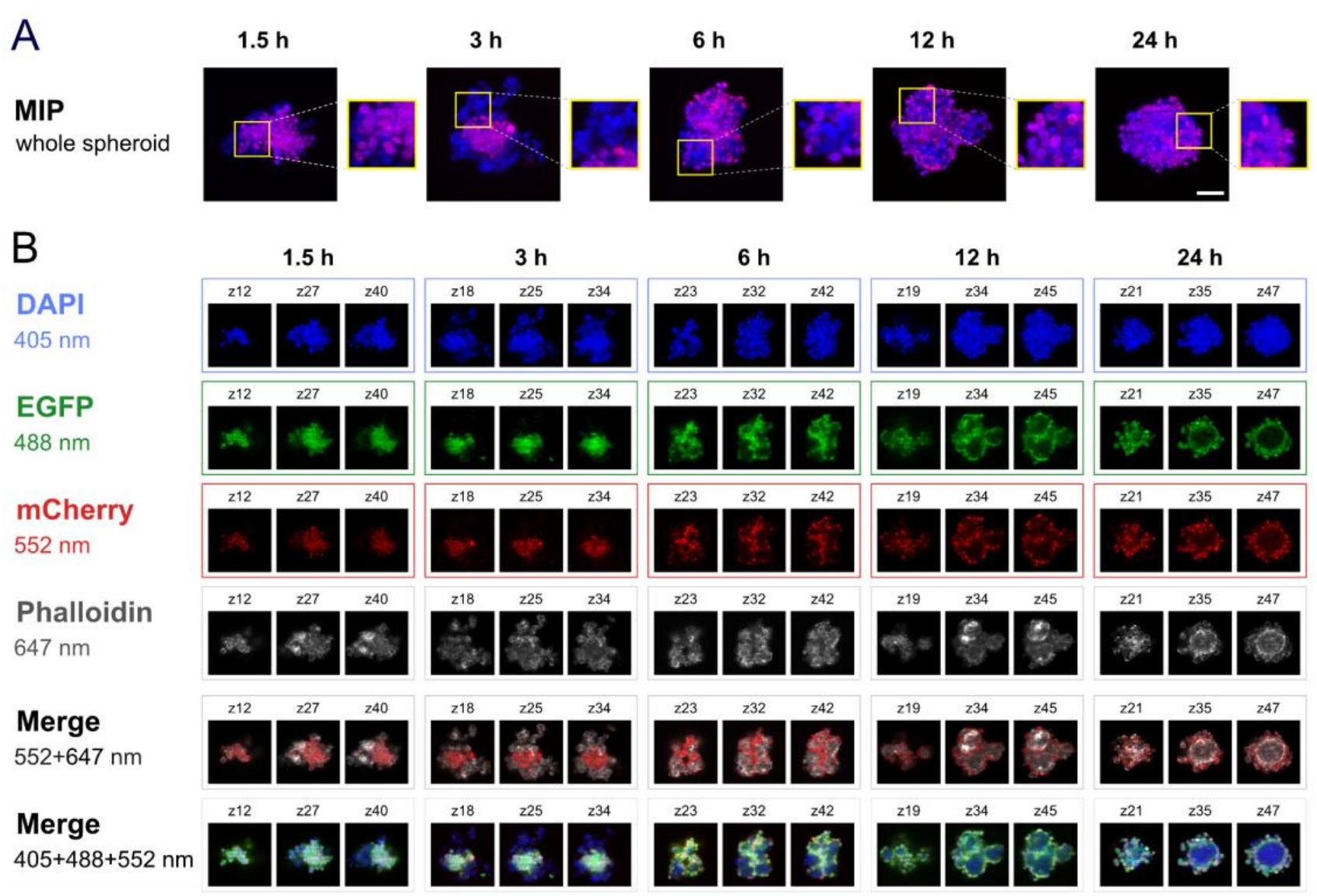
3D fluorescence imaging of fixed HeLa Kyoto-MRC-5 co-culture spheroids at different time points following fibroblast addition. (**A**) Maximum intensity projections (MIPs) of whole spheroids acquired by light-sheet fluorescence microscopy at 1.5, 3, 6, 12 and 24 hours after MRC-5 fibroblast addition, showing the merged DAPI (405 nm, blue) and H2B-mCherry (552 nm, red) channels. Scale bar: 50 µm. Yellow boxes indicate the regions shown at higher magnification (45% magnification). (**B**) Representative optical sections from the 3D image stacks from the top, middle, and bottom regions for each time point. The fluorescence channels show DAPI-stained nuclei (405 nm, blue), EGFP-α-tubulin (488 nm, green), H2B-mCherry (552 nm, red) and phalloidin-labelled cytoskeleton (647 nm, white). Merged images of the mCherry and phalloidin channels (552 + 647 nm), as well as the DAPI, EGFP, and mCherry channels (405 + 488 + 552 nm) are also shown. The z-position of each optical section is indicated above the corresponding image. Image dimensions: 294 × 294 µm.

**Figure 4.**
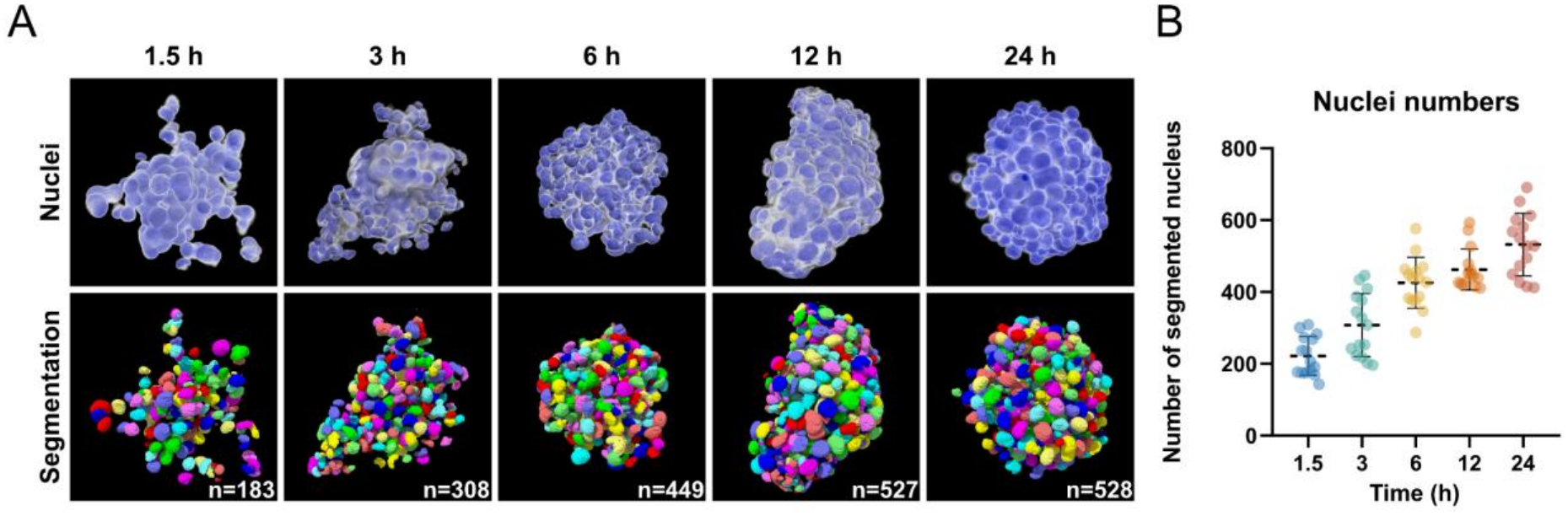
Nuclear segmentation and quantification of LSFM images of fixed 3D co-culture spheroids at different time points following MRC-5 fibroblast addition. (**A**) Representative 3D renderings of spheroid nuclei (upper row) and the corresponding nuclear segmentation results (lower row) at 1.5, 3, 6, 12 and 24 h. Nuclear segmentation of the LSFM images was performed using CellTouch, and the resulting segmentations were visualised using BIAS software. The *n* values indicate the number of segmented nuclei in each representative spheroid. (**B**) Number of segmented nuclei per spheroid at each time point. Each dot represents one spheroid.

The live-cell imaging dataset can be used to examine the distribution of the two cell populations, their spatial interactions and their dynamic behaviour during development. The high-throughput nature of the dataset allows population-level trends and temporal changes to be assessed efficiently. In contrast, LSFM data enables single-cell-level analysis, providing more detailed information on individual cell morphology, position, and spatial relationships, as well as changes in these features over time. The 3D image data can be used to quantify spheroid morphology, and these measurements can be compared across different time points to assess changes in spheroids between developmental stages.

Beyond biological applications, the dataset can also support the development and evaluation of computational methods for analysing 3D microscopy data, including cell detection, segmentation, tracking and quantitative analysis^18^. Live-cell time-resolved data can also be used to investigate cell trajectories and dynamic changes in cellular behaviour over time^19^.

Furthermore, the dataset includes automatically generated nuclear segmentation masks that can serve as reference data for benchmarking and evaluating the performance of different image analysis pipelines, as well as for the generation of curated annotations or training data. Such comparisons may help assess how accurately and reliably different pipelines identify and quantify individual cells within complex 3D structures.

Importantly, the two datasets provide a methodological example of how high-throughput live-cell imaging and LSFM can be combined to study the spatiotemporal dynamics of 3D co-culture spheroids that cannot be obtained from either modality alone. Live-cell imaging offers high temporal resolution and throughput, enabling the monitoring of cellular behaviour across multiple samples.

Conversely, LSFM delivers complementary 3D information at single-cell resolution, allowing a more detailed analysis of cell morphology and spatial distribution but at lower throughput. By combining these approaches, it becomes possible to link large-scale observations of cellular behaviour with detailed structural and morphological information. This integrated framework enables the study of how hundreds of cells interact, communicate, organise, and respond within a physiologically relevant 3D environment, providing a more comprehensive understanding of spheroid development and cellular dynamics than either technique could achieve independently.

## Methods

### Cell cultures

Two cell lines were used in this study: Hela Kyoto (Cell Lines Service, Eppelheim, Germany) human cervical adenocarcinoma cell line expressing EGFP-α-tubulin and H2B-mCherry, and the MRC-5 (American Type Culture Collection - ATCC, Manassas, VA, USA) human lung fibroblast cell line. Both cell lines were maintained following the distributor’s guidelines. For the complete media of Hela Kyoto, Dulbecco’s Modified Eagle Medium (DMEM, Corning Inc., Corning, NY, USA) was supplemented with 10% Fetal Bovine Serum (FBS, Corning), 1% L-Glutamine (Thermo Fisher Scientific, Waltham, MA, USA), G418 (Gibco, Thermo Fisher Scientific) in the final concentration of 0.5 mg/ml and Puromycin (Sigma-Aldrich, St. Louis, MO, USA) in the final concentration of 0.5 µg/ml. For culturing the MRC-5 cells we used Eagle’s Minimum Essential Medium (EMEM, Corning) supplemented with 10% FBS (Corning), 1% Penicillin/Streptomycin/Amphotericin B (P/S/A, Thermo Fisher Scientific), 1% L-Glutamine (Thermo Fisher Scientific), 1% Minimum Essential Medium Non-essential amino acids (MEM-NEAA, Thermo Fisher Scientific) and 1% Sodium pyruvate (Thermo Fisher Scientific). For the co-culture experiments, the medium consisted of DMEM supplemented with 10% FBS, 1% L-glutamine, and 1% P/S/A. Cells were kept at 37°C in a humidified incubator with 5% CO2.

### Spheroid generation

Multicellular spheroids were generated using the liquid overlay method in 384-well U-bottom ultra-low-attachment plates (Greiner Bio-One, Kremsmünster, Austria). To maintain the desired ratio between the two cell lines, 60 HeLa Kyoto cells were seeded on the first day of the experiment. Exactly 24 hours later, the MRC-5 fibroblasts were stained with CellTracker Deep Red (Invitrogen, Thermo Fisher Scientific) in suspension, as described in the staining procedure. A total of 240 stained fibroblasts were subsequently added to the pre-formed tumor spheroids. For live-cell imaging, the plates were placed to the confocal imaging system (Operetta CLS High-Content Analysis System) immediately after fibroblast addition (see the Image acquisition section). For LSFM, separate samples were fixed at 1.5, 3, 6, 12, and 24 hours after co-culture utilisation. For fixation, approximately half of the medium was removed from each well and replaced with 4% paraformaldehyde (PFA). The samples were incubated for 1 hour at room temperature, washed three times with phosphate-buffered saline (PBS, Capricorn Scientific GmbH, Ebsdorfergrund, Germany), and stored in PBS at 4 °C until further processing.

### Staining and optical clearing process

To distinguish the two cell populations within the co-culture spheroids, the MRC-5 fibroblasts were stained with Cell Tracker Deep Red, at a final concentration of 0.5 µM for 30 minutes in suspension, prior to their addition to the pre-formed tumor spheroids. Following fixation spheroids underwent optical clearing and additional staining to improve image quality and enable visualisation of cellular structures for LSFM. Spheroids were incubated in 2% Triton-X for 48 hours followed by washing in PBS. In order to visualize the cytoskeleton spheroids were labelled with Alexa Fluor 647-conjugated phalloidin (BioLegend, San Diego, CA, USA) at a 1:250 dilution for 1 hour at room temperature. After staining the samples were washed with PBS and stored in PBS until imaging.

### Sample preparation for microscopy

Prior to LSFM individual spheroids were transferred into the compartments of a modified version of the custom-designed HCS foil multiwell plate developed by Diosdi et al.^6^ The spheroids were embedded in 2% low-melting agarose gel (Thermo Fisher Scientific) to maintain their position during imaging. The plate was subsequently filled with distilled water, which served as the immersion media during image acquisition.

### Image acquisition

Live-cell imaging was performed using a Revvity Operetta CLS High-Content Analysis System (Revvity, Waltham, MA, USA), enabling the monitoring of cellular behaviour over time. The dataset comprises 60 spheroids (n = 60), with brightfield images and three fluorescence channels acquired over 24 hours. The first experiment included 60 sequential time points, while the second and third experiments each included 64 sequential time points (Fig. 2). Images were acquired at 15-minute intervals during the first 30 time points (covering the first 7.25 hours), followed by 30-minute intervals for the remaining 30 or 34 time points, respectively (up to 24 hours). The fluorescence channels corresponded to excitation wavelengths of 488, 552 and 638 nm. Imaging was performed using a 20× objective, with an image resolution of 1080 × 1080 pixels and a z-step size of 5 µm. The exact laser intensity and exposure time settings for each fluorescence channel are provided in metadata text files included in the corresponding folders on *Figshare*.

For single-cell-level 3D imaging, 15 spheroids were fixed at five time points (1.5, 3, 6, 12 and 24 hours after fibroblast addition), giving a total of 75 spheroids for LSFM (n = 75) (Fig. 3). Imaging was performed using a Leica TCS SP8 confocal microscope equipped with a Digital LightSheet (DLS) module (Leica Microsystems, Wetzlar, Germany). Images were acquired in four fluorescence channels at excitation wavelengths of 405, 488, 552 and 647 nm. The exact laser intensity and exposure time settings for each channel are provided in metadata text files included in the corresponding folders on *Figshare*. The exposure time was 200 ms for each channel. A 25×/0.95 detection objective equipped with a 2.5 mm mirror device was used for light-sheet imaging. Images were captured using an sCMOS DFC9000 Leica camera at a resolution of 2048 × 2048 pixels, with a z-stack step size of 2 µm.

### Image analysis

To obtain an approximate measure of spheroid cellularity, nuclei were segmented from the light-sheet fluorescence microscopy volumes (voxel size 2 × 0.144 × 0.144 µm) with CellTouch ^17^ (https://github.com/grexai/CellTouch), a U-Net-based model for instance segmentation of densely packed nuclei in 3D. Similarly to Cellpose ^20^, the network predicts a flow field that points to each nucleus centre. It also predicts a contact field that marks the borders between touching nuclei, and these are removed from the foreground so that adjacent nuclei are separated. We used the released spheroid weights on the native image grid (https://huggingface.co/grexai/Celltouch). Image intensities were clipped at the 99.5th percentile prior to analysis, and segmentation was performed using sliding-window inference on the three-dimensional volumes. In total, 29,254 nuclei were identified across the dataset.

### Data Records

The microscopy datasets are publicly available on *Figshare* as a single Collection containing four Items. The Collection comprises two complementary imaging datasets of HeLa Kyoto–MRC-5 co-culture spheroids:

i. three Items containing live-cell time-lapse 3D images acquired using the Operetta CLS High-Content Analysis System, corresponding to the three independent experiments;
ii. one Item containing fixed-sample 3D images acquired using the Leica SP8 Digital LightSheet microscope.

*Figshare Collection*: https://doi.org/10.6084/m9.figshare.c.8778261

All images are provided as individual “.tiff” files, organised hierarchically according to spheroid (*SP*), time point (*TP*), imaging channel (*CH*), and z-slice (*SL*).

### Dataset A – Live-cell imaging (Operetta CLS)

The Dataset A contains images of 60 spheroids (*SP01*–*SP60*), each acquired at 64 sequential time points (*TP01*–*TP64*) over 24 hours. The first experiment includes 60 sequential time points (*TP01*–*TP60*), whereas the second and third experiments each include 64 sequential time points (*TP01*–*TP64*). Images were acquired at 15-minute intervals for the first 30 time points, followed by 30-minute intervals for the remaining 34 time points. Each time point includes four imaging channels (*CH01*–*CH04*): brightfield for visualising overall spheroid morphology; EGFP-α-tubulin (488 nm), labelling microtubules in HeLa Kyoto cells; H2B-mCherry (552 nm), labelling HeLa Kyoto cell nuclei; and CellTracker Deep Red (638 nm), labelling the cytoplasm of MRC-5 fibroblasts. Each channel was acquired at seven z-slices (*SL01*–*SL07*), corresponding to 28 TIFF files per time point. The total number of images across the three experiments is therefore 105,280.

The filename convention is:

*HELA20MRC580_Confocal_SPNN_TPMM_CHXX_SLYY*.tiff

where *NN* = *01–60* identifies the spheroid, *MM* = *01–60/64* the time point (depending on the experiment), *XX* = *01–04* the channel, *YY* = *01–07* the z-slice.

To support data reproducibility, dedicated metadata “.txt” files are also included in the *Figshare* dataset, providing the microscopy settings for each image acquisition.

### Dataset B – Fixed light-sheet imaging (Leica SP8)

The dataset contains 75 fixed spheroids acquired at five experimental time points (1.5, 3, 6, 12, and 24 hours after fibroblast addition), with 15 spheroids (*SP01*–*SP15*) per time point (*TP01*–*TP05*). Each spheroid was imaged in four fluorescence channels (*CH01*–*CH04*): DAPI (405 nm), labelling the nuclei of all cells; EGFP-α-tubulin (488 nm), visualising microtubules in HeLa Kyoto cells; H2B-mCherry (552 nm), labelling HeLa Kyoto cell nuclei; and phalloidin (647 nm), labelling F-actin in all cells. The number of z-slices varied between 45 and 118 per image stack.

The filename convention is:

*HELA20MRC580_LightSheet_SPNN_TPMM_CHXX_SLYY*.tiff

where *NN* = *01*–*15* identifies the spheroid within each time point, *MM* = *01*–*05* the time point, *XX* = *01*–*04* the channel, *YY* the z-slice, whose maximum value depends on the individual spheroid.

In addition to the raw image files, a nuclear segmentation mask is provided for each of the 75 spheroids. These files follow the naming convention *HELA20MRC580_LightSheet_SPNN_TPMM_mask*.

To support data reproducibility, dedicated metadata “.txt” files are also included in the *Figshare* dataset, providing the microscopy settings for each image acquisition.

### Technical Validation

Technical validation of the dataset focused on ensuring image quality, consistency of experimental execution, and reliability of automated segmentation outputs. All experiments were conducted using standardized procedures and automated time-lapse acquisition under controlled environmental conditions. Image quality was assessed prior to inclusion in the dataset based on predefined criteria, including correct focus, and stable illumination. Entire experimental runs that did not meet these criteria were excluded to maintain internal consistency.

## Data Availability

The microscopy image dataset is deposited in FigShare at https://doi.org/10.6084/m9.figshare.c.8778261 and is accessible under a CC BY 4.0 license.

## Acknowledgements

The authors acknowledge support from the TKP2021-EGA09 (TKP-31-8/PALY-2021), TKCS-2024/73, Horizon-BIALYMPH (2023-1.2.1-ERA_NET-2023-00002), Horizon - SYMMETRY (2019-2.1.7-ERA-NET-2022-00044), Horizon-RIA - SWEEPICS (101135053), Horizon 2020 - FAIR CHARM (101016457), HAS-NAP3 (NAP2022-I-6/2022), PerMel-AI (EPPERMED2024−590), OTKA-SNN_21 (139455/ARRS) and NKKP (ADVANCED_24_151202), 2026-4.1.1-MISSZIÓK-2026-00025 F.P. acknowledges support from the MAECI Science and Technology Cooperation Italy-South Korea Grant Years 2026–2028 by the Italian Ministry of Foreign Affairs and International Cooperation (CUP project: J53C26000240006). M.H. acknowledges support from the János Bolyai Research Scholarship of the Hungarian Academy of Sciences and the NKKP (STARTING_25_152376). N.H. acknowledges support from the Ministry for Innovation and Technology of Hungary from the National Research, Development and Innovation Fund, financed under the Cooperative Doctoral Programme funding scheme (Project no. [EKÖP-KDP-4/2025]).

## Author Contributions

Conceptualization: N.H., M.H., A.D., P.H.;

Data curation: N.H., V.P., F.P., I.G., A.D.;

Formal analysis: N.H., V.P., F.P., M.H., A.D.;

Funding acquisition: F.P., M.H., P.H.; Investigation: N.H., M.H., I.G., A.D.;

Methodology: N.H., L.G., M.H., A.D.;

Project administration: N.H., F.P., M.H., A.D., P.H.;

Resources: F.P., M.H., P.H.;

Software: N.H., V.P., I.G.;

Supervision: F.P., M.H., A.D., P.H.;

Validation: N.H., F.P., M.H., A.D., P.H.;

Visualization: N.H., L.G.;

Writing - original draft: N.H., L.G., V.P., I.G., M.H.

Writing - review & editing: F.P., P.H., A.D.;

